# Hexamerin mRNA suppression impairs fecundity and reduces *Plasmodium* oocyst burden in *Anopheles stephensi*

**DOI:** 10.64898/2026.12.22.776270

**Authors:** Vartika Srivastava, Pooja Yadav, Sanjay Tevitiya, Seena Kumari, Jaspreet Kaur, AP Aswathi, Agam P Singh, Rajnikant Dixit

## Abstract

Hexamerins are hemocyanin-derived storage proteins that contribute to amino-acid availability during periods of high metabolic demand in insects, yet their contribution to adult mosquito reproduction and *Plasmodium* development remains incompletely defined. Here, we characterized the expression pattern and functional role of *Anopheles stephensi* hexamerin (*AsHex*) in adult females.

Spatio-temporal transcript profiling showed predominant expression of *AsHex* in the fat body with a transient increase at 24 h post-blood meal, synchronizing with active vitellogenesis. RNA interference-mediated *AsHex* mRNA suppression significantly reduced egg output. *AsHex* silencing reduced egg output with no evidence of mature eggs being retained in the ovaries. Concurrently, *AsHex*-silenced females infected with *Plasmodium berghei* harboured significantly fewer midgut oocysts than infected controls. Egg output was also lower in infected females than in uninfected control females.

Collectively, these findings support a role for *AsHex* in normal adult female fecundity, and its mRNA suppression is associated with reduced *P. berghei* midgut oocyst burden. The reduced reproductive output observed in infected females in comparison to uninfected controls raises the possibility that mosquito reproduction and parasite oocyst development are influenced by changes in nutrient availability. However, the present findings do not establish whether these phenotypes are mechanistically linked or whether the two processes compete for shared nutrient reserves. This potential nutritional trade-off between reproduction and *P. berghei* oocyst development remains a hypothesis that requires further experimental investigation.

## Introduction

Malaria remains a major global public health challenge, and its transmission relies on interactions between *Plasmodium* parasites and their mosquito vectors. *Anopheles stephensi* is a well-established malarial vector in urban settings and serves as an efficient vector for both *Plasmodium vivax* and *P. falciparum. An. stephensi* is the primary cause of an urban malaria outbreak in Africa, underscoring the serious threat this mosquito poses to public health (1). The spread of *An. stephensi* in quickly growing metropolitan areas may present a problem for malaria control programs in terms of public health implications. Comprehending the physiological processes that influence mosquito reproduction and parasite development may help identify new metabolic targets relevant to malaria control.

After a mosquito ingests an infectious blood meal, *Plasmodium* parasites undergo complex developmental stages in the vector that culminate in the production of sporozoite, which migrate to the salivary glands and can be transmitted during a subsequent blood meal (2).Parasite development depends on exploiting nutritional resources from host and vector, needs important understanding of vector metabolic pathways and potentially disrupting, making the study of vector metabolic pathways important for understanding vector–parasite interactions and identifying potential metabolic targets for malaria control (3).

Hexamerins are members of the hemocyanin superfamily and represent an important class of insect storage proteins, generally composed of six subunits. They are predominantly synthesized in the fat body, secreted into the haemolymph, and subsequently accumulated in tissues as reserves of amino acids (4,5). These reserves are mobilized during physiologically demanding processes, particularly metamorphosis, non-feeding developmental periods, and reproduction. In addition to their established nutritional storage function, hexamerins have also been implicated in cuticle formation, developmental regulation, and the transport of certain small molecules. In mosquitoes, two major hexamerin subfamilies, Hexamerin-1 (Hex-1) and Hexamerin-2 (Hex-2), have been described, although their subunit composition and accumulation patterns differ among species. In *Aedes aegypti*, two major hexamerin complexes, *AaHex*-1 and *AaHex*-2, have been characterized. In contrast, *Anopheles gambiae* possesses three major complexes, comprising two homohexamers (*AgHex*-1.1 and *AgHex*-1.2) and one heterohexamer (*AgHex*-2). These differences suggest that hexamerin composition and functional diversification may vary among mosquito species, potentially reflecting their distinct developmental and physiological requirements. (6,7)

*Plasmodium* development within the vector needs nutrients from its host to complete sporogony (8). Since parasite development and egg production occur concurrently within the same physiological period, infection may be associated with changes in vector reproductive output. Based on metabolomics and transcriptomic studies, there is mounting evidence postulating that *Plasmodium* infection modulates carbohydrate, lipid, and amino acid metabolism and is frequently associated with reduced mosquito fecundity (9,10). However, the physiological mechanism governing this parasite-induced decreased fecundity within the vector remains poorly understood. Specifically, it is unclear how nutrient storage protein coordinates with the temporal overlap between *Plasmodium* development and mosquito egg development, whether acting as a common nutrient reservoir for both processes.

In a recent study, we have identified and functionally characterized hexamerin homolog protein (*AsHex)*, playing dynamic regulation during metamorphosis process in the aquatic developmental stages of the mosquito *Anopheles stephensi* (7). Here, we extended the investigation to explore the possible physiological role of hexamerin in the adult female mosquito by characterizing the spatio-temporal expression pattern and elucidating its function *via* RNA interference. Therefore, we characterized *AsHex* transcript abundance in adult female tissues and after blood feeding, used dsRNA-mediated knockdown to test its contribution to egg production, and quantified *P. berghei* midgut oocysts after *AsHex* depletion. We also compared reproductive output in infected and uninfected conditions.

Here, we investigated the possible role of *AsHex* in adult female mosquito physiology by characterizing its tissue-specific and post-blood-meal expression, assessing the effects of RNAi-mediated knockdown on egg production, and quantifying *P. berghei* midgut oocyst burden. We also examined reproductive output in infected and uninfected mosquitoes. This study was designed to characterize the phenotypic associations between *AsHex* depletion, mosquito fecundity, and parasite oocyst burden and to develop a working hypothesis for future studies of nutritional physiology. Direct measurements of *AsHex* protein abundance, amino-acid flux, nutrient partitioning, and parasite transmission were not performed.

## 2. Materials and methods

### 2.1 Rearing of mosquitoes

Under controlled conditions (28 ± 2 °C, 60–80% relative humidity, and a 12:12 h light/dark cycle), the *An. stephensi* colony was reared and maintained at the Central Insectary Facility of the ICMR–National Institute of Malaria Research (NIMR). Initially, eggs were allowed to hatch in plastic cups containing water. 1000-1500 Larvae and pupae were maintained in sterilized enamel trays (35 × 15 cm) and provided with insectary food (IF), consisting of a mixture of fish food (Gold Tokyo, India) and dog food (Pet Lover’s Crunch Milk Biscuit, India). Pupae were collected and transferred to bowls placed inside insectary cloth cages for adult emergence. After maturation, female mosquitoes were provided with rabbit blood meal for egg development and subsequent oviposition. The colony was maintained through successive gonotrophic cycles. All mosquito rearing and maintenance procedures were approved by the Institutional Animal Ethics Committee of ICMR—National Institute of Malaria Research, (NIMR/IAEC/2017-1/07) (11).

### 2.2 Mosquito tissue collection

As per the experimental requirement, the desired tissues were collected from 4-day-old *An. stephensi* mosquitoes to evaluate spatial–temporal expression. For this purpose, ice-anesthetized mosquitoes (25 mosquitoes) were placed on a slide under the dissecting microscope and dissected using a sharp needle. Different tissues, including the midgut (MG), fat body (FB), and female reproductive organs (FRO), were dissected and transferred to RNase-free microcentrifuge tubes containing 100 μL TRIzol reagent (RNAiso Plus, Takara Bio, Kusatsu, Japan) as described previously (12). To explore the expression of hexamerin post-blood-feeding, we focused on relevant tissues such as the fat body and midgut in both naive sugar-fed and blood-fed mosquitoes of the same cohort at pre-defined time intervals. The exact number of mosquitoes used in gene expression data analysis is included in the respective part in the results.

To collect the samples, post-blood meal, initially targeted tissues were collected from sugar-fed mosquitoes aged 3–4 days, while to meet the blood-fed condition, a live and healthy rabbit was placed inside a mosquito cage for blood-feeding. Selected tissues were collected from a fully engorged female mosquito at 12 h, 24 h, 48 h, and 72 h after the blood meal for detailed tissue-specific gene expression analysis. The fat body was recovered by extracting all abdominal tissues from the last two abdominal segments and then forcibly tapping the abdominal carcass until pale yellow fat body oozed out (12).

### 2.3 Total RNA isolation, cDNA synthesis and quantitative RT-PCR

Total RNA was extracted from the dissected tissue samples using the TRIzol reagent protocol. The concentration and purity of RNA was assessed on the basis of absorbance ratios taken by NanoDrop 2000 (ND-2000c) spectrophotometer (Thermo Scientific, USA). Further, complementary DNA (cDNA) was synthesized by using 1 μg of total RNA as input with the help of the Verso cDNA synthesis kit (Thermo Scientific, USA) (13). *Actin* was used as a reference gene (ST_1,) in conventional PCR to evaluate the quality of the cDNA. To further evaluate the relative expression levels of the target gene, quantitative real-time PCR (qRT-PCR) was performed using SYBR Green qPCR Master Mix (Thermo Scientific) on a CFX96 real-time PCR detection system (Bio-Rad, USA). The thermal cycling conditions were as follows: an initial denaturation step at 95 °C for 15 minutes, followed by 40 amplification cycles consisting of 10 seconds at 95 °C, 15 seconds at 52 °C for annealing, and 22 seconds at 72 °C for extension. *RPS7*, was further selected as a reliable internal control having stable expression throughout different stages of the mosquito. The relative quantification was examined using the 2^−ΔΔCt^ method.

### 2.4 dsRNA-mediated gene silencing in the female adult mosquitoes

#### 2.4.1 Targeted dsRNA synthesis

To suppress *AsHex* mRNA expression, gene-specific primers incorporating T7 promoter sequences were designed for double-stranded RNA (dsRNA) synthesis, as detailed in (ST1,SF 1), followed by PCR-based gene amplification. The PCR-amplified product was first validated through agarose gel electrophoresis, and subsequently purified using the GeneJET PCR Purification Kit (Thermo Scientific, #K0701). The purified DNA template was then used to synthesize dsRNA employing the Transcript Aid T7 high yield transcription kit (Ambion, USA; Cat No, K044) (13). For the relative expression study, *GFP* dsRNA as a control was synthesized using the same procedure and conditions.

#### 2.4.2 dsRNA injection to female adults

The resulting reaction product described earlier was again purified and quantified and approximately 69 nL (∼3 ug/uL) was injected into the thoracic region of a 1–2 day old cold-anesthetized mosquito using a nano-injector (Drummond Scientific, Broomall, PA, USA, Cat# 13681455). For the negative control group, dsRNA targeting *GFP* was injected into the mosquitoes of the same cohort. Injected mosquitoes were maintained under standard insectary conditions and used for transcriptional and phenotypic evaluation at different time points (SF2) post-injection. Knockdown efficiency was assessed by qRT-PCR using fat-body samples pooled from 20 mosquitoes per biological replicate, using the RNA isolation, cDNA synthesis, and qPCR protocol described above (14).

### 2.5 Egg laying assay

To assess the impact of *AsHex* knockdown on fecundity, after 72 h post-injection, ds*AsHex*-RNA and ds*GFP* -RNA injected females were blood-fed via membrane feeding. Only females judged to be fully engorged based on visual assessment were retained for subsequent analysis, while partially fed females were excluded and maintained under standard insectary conditions (28 ± 2 °C temperature, 60–80% relative humidity, and a 12:12 h light/dark cycle). At 72 h post-blood meal, each female was transferred to an individual oviposition cup containing moistened filter paper and water for oviposition. Eggs laid on the filter paper were counted under a stereomicroscope and expressed as eggs per female (14). Females that failed to blood-feed or did not survive to the oviposition endpoint were excluded from analysis; each biological replicate comprised multiple individually caged females, with each female representing one data point. Fecundity (eggs/female) was compared between *dsAsHex* and *dsGFP* groups using the unpaired two-tailed Student’s *t*-test in GraphPad Prism version 10.4.1

### 2.6 Experimental animals

Eight-week-old mice were obtained from the in-house breeding facility of the National Institute of Immunology (NII), New Delhi, India, and used for parasite maintenance and mosquito feeding. All animal experiments were conducted in accordance with the protocol approved by the Institutional Animal Ethics Committee (IAEC) of NII (approval no. NII/IAEC/534/19), a committee registered for control and supervision of experiments on Animals (CPCSEA). Animal procedures were performed in accordance with applicable institutional and national guidelines. At the end of each experiment, mice were humanely euthanized by cervical dislocation under deep anaesthesia induced by intraperitoneal administration of ketamine (80 mg/kg body weight) and xylazine (5 mg/kg body weight) (15).

### 2.7 *Plasmodium berghei* ANKA maintenance and mosquito infection

Mice were used for feeding mosquitoes and for maintenance of *Plasmodium berghei* ANKA, which had biological characteristics similar to those of the wild-type strain. The life cycle of the parasite was sustained by serial passage between mice and mosquitoes. The mosquitoes used for the study were 4–5 days post-emergence and had been deprived of sugar and water sources overnight before being fed blood from mice. The next day, the mosquitoes were allowed to feed on mice for 10-15 min and were infected with *Plasmodium*. For each replicate, about 70–75 mosquitoes were used; however, due to high mortality rate after the feeding process, the number of surviving mosquitoes decreased to 20–25. All conditions used in the study were repeated in three biological replicates for both control and experimental conditions. At the time of mosquito feeding, the gametocytemia level in the donor mice was 0.2–0.3%, with parasitemia of 2.5–3.13% (16).

Only the fully engorged mosquitoes were used for further analysis, while those that partially took blood meals were removed from the experiment. In order to keep conditions similar between the experimental and control groups, both groups of mosquitoes were allowed to feed from the same infected mice during each replication of the experiment. The post-blood-feeding mosquitoes were kept in an environment of 19–20°C with 70–80% relative humidity and a 12-hour photoperiod for 12-14 days following the infection. On the 14th day post-infection, mosquito midguts were collected in 100 μl TRIzol and were stained with 2% mercurochrome.

### 2.8 Statistical analysis

Statistical analysis was performed using GraphPad Prism version 10.4.1; one-way ANOVA was applied for multi-group comparisons, followed by Dunnett’s multiple comparisons post-hoc test. Statistical significance was determined using the Shapiro–Wilk test, for normality followed by Mann Whitney test. For pairwise comparisons between the control and silenced groups, an unpaired two-tailed Student’s *t*-test was performed and was defined at *p* < 0.0001, and exact *p*-values are reported in the corresponding figure legends. Confidence intervals (95% CI) for mean differences were also calculated to provide an estimate of effect size and the precision of the observed differences. Biological experimental conditions were replicated three times to ensure data reliability and reproducibility.

## 3. Results and Discussion

### 3.1 *AsHex* expression patterns in different female adult tissues and post-blood meal

To investigate the tissue-specific expression of *AsHex*, transcript (XP_035914531.1) abundance was examined in adult male (SF3) and female mosquito tissues. Initially, *AsHex* expression was assessed in the fat body, midgut, reproductive organ, and brain. Expression was highest in the fat body, whereas substantially lower transcript abundance was observed in the other tissues (Fig. 1a). Next, *AsHex* expression in the fat body was examined following blood feeding. *AsHex* transcript abundance was highest at 24 h post-blood meal (PBM), whereas lower expression levels were observed at 12, 48, and 72 h PBM (Fig. 1b). This preliminary expression pattern suggests a possible temporal association between blood feeding and *AsHex* transcription. The functional significance of the observed changes in *AsHex* transcript abundance remains to be explored (17,18).

**Figure 1:**
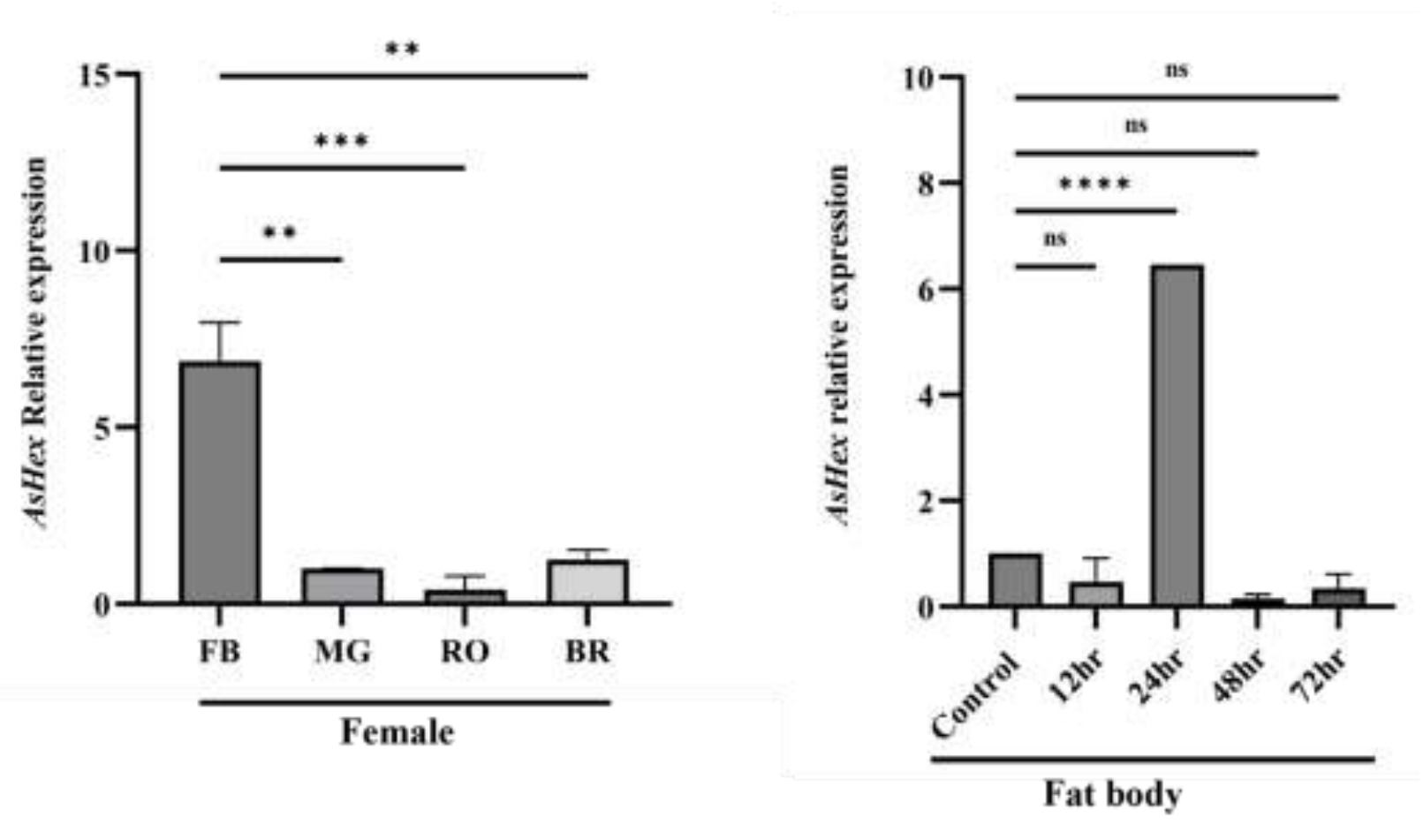
Relative tissue-specific and time-dependent transcriptional expression profiles of *AsHex* in *An. stephensi*. (a) *AsHex* expression across the different tissues showed the highest MG (*p<*0.0018), whereas no significant differences were observed in the RO (*p<*0.7547), and Br (*p<*0.9726) in adult females. Relative expression was analysed using sugar-fed fat body as the reference control (n = 25, N = 3). (b) Temporal dynamics of *AsHex* expression following blood feeding show FB, up-regulated expression at 24 h PBM (*p* < 0.0001), whereas no significant expression at 12 h (*p*< 0.7925), 48 hr (*p* < 0.4699), and 72 hr (*p* < 0.6578). All the post-blood meal expression assays were performed across three independent biological replicates, and sugar-fed female fat body was considered as a control for all test samples (n = 25, N = 3). Statistical significance was determined using one-way ANOVA followed by Dunnett’s multiple comparisons test. Significance levels: **** *p* < 0.0001; ** *p* < 0.001; (N = number of biological replicates, n = number of mosquitoes for sample collection). Here, FB: Fat Body MG: Midgut, Br: Brain, RO: Reproductive organ.

### 3.2 *AsHex* contributes to mosquito fecundity

To test the functional role of *AsHex* during reproduction, its expression was suppressed using RNAi. At 72 h post-injection, qRT-PCR revealed a reduction in *AsHex* transcript abundance in the knockdown group (Fig. 2a). No mortality was observed in either group during the experimental period, suggesting that the injection procedure and treatment conditions were not associated with increased mortality under test conditions. Following a blood meal, *AsHex-silenced* females laid significantly fewer eggs than *dsGFP-*injected controls (Fig.2b). Examination after oviposition did not reveal retained mature eggs in the ovaries, making egg retention an unlikely primary explanation for the lower egg counts. Therefore, the data suggest the supporting role of *AsHex* in maintaining normal reproductive output.

**Fig 2.**
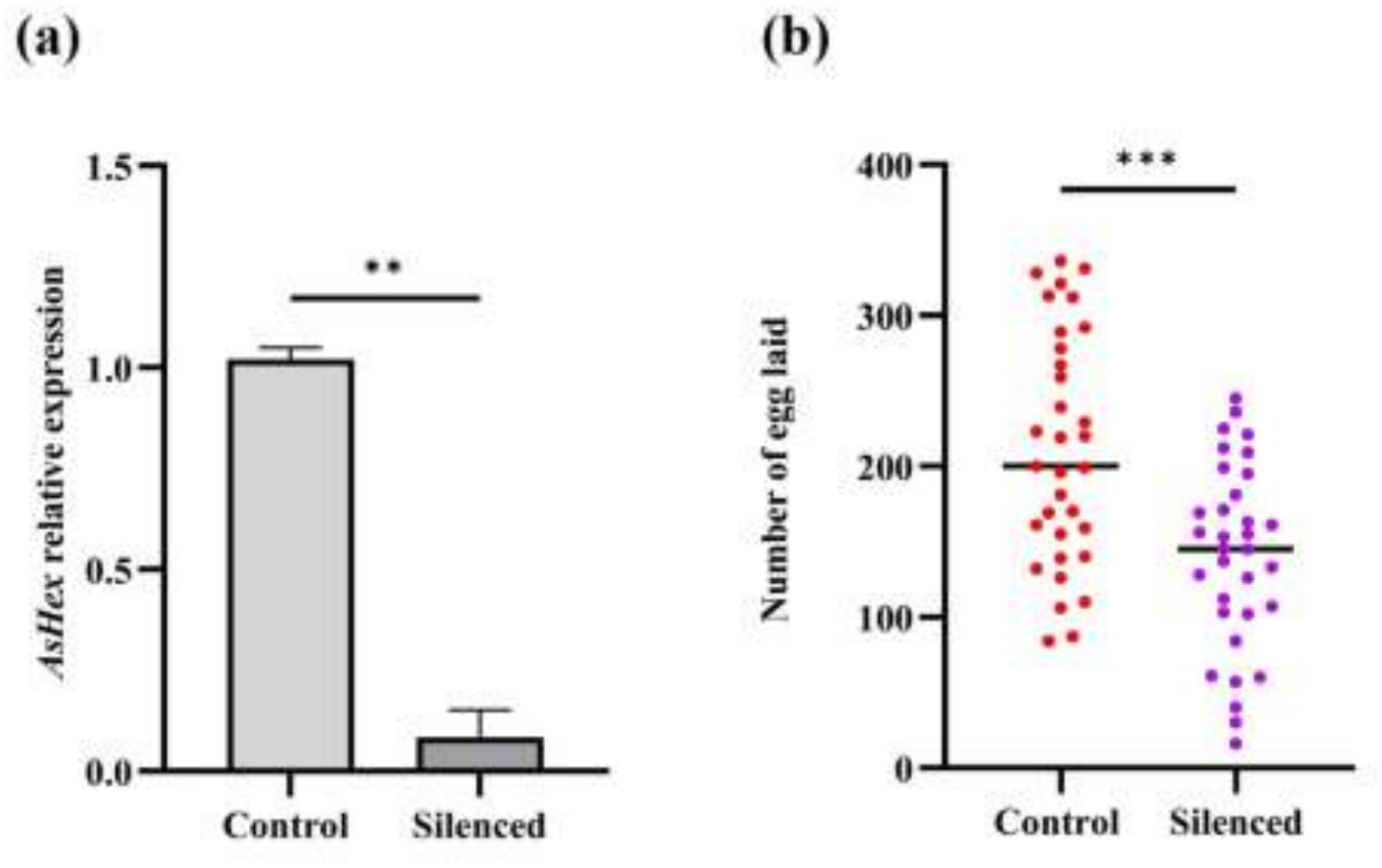
RNAi-mediated knockdown of *AsHex* interferes with reproductive outcome in female mosquitoes. **(a)** Relative expression analysis of *AsHex* in the adult female of 1-2day old injected with *AsHex* dsRNA, found decreased expression of *AsHex* compared with *GFP* dsRNA-injected which was taken as controls (*p* < 0.0027) (n = 25, N = 3). **(b)** Impact of *AsHex* knockdown on egg count. Here, Dot-plot analysis revealed a significant reduction in the number of eggs laid in *dsAsHex*-injected females compared with *dsGFP* controls (*p* < 0.0018) (n = 8, N = 3). Each dot represents the number of eggs laid per female. Statistical significance was determined using the Shapiro–Wilk test, for normality followed by Mann Whitney test. Significance levels: ** *p* < 0.0005; (N = number of biological replicates, n = number of mosquitoes for sample collection).

Mosquito reproduction is strongly nutrient dependent - and blood meal-derived amino acids, lipids, iron, cholesterol, and other nutrients also contribute to egg development (19). The fat body plays the central role in nutrient processing and mobilization during vitellogenesis. The substantial reduction in egg production following *AsHex* knockdown indicates that *AsHex* is functionally associated with normal reproductive output and may contribute to meeting the nutritional demands of vitellogenesis. These findings extend the functional correlation of hexamerins role in amino acid storage and reproductive physiology in the adult *An. stephensi*, as reported earlier in other insects (6,18,20,21).

Comparative studies in other mosquito species provide further support for the physiological importance of hexamerins. In *Ae. aegypti*, two distinct hexamerin complexes, *AaHex*-1 and *AaHex-*2, have been characterized, with differences in their subunit composition, amino-acid content, and developmental accumulation. *AaHex*-2 represents a major hexamerin in late larval haemolymph, whereas *AaHex*-1 accumulates prominently in the fat body during early pupal development (6,7). Furthermore, the preferential accumulation of the methionine-rich *AaHex*-1γ subunit in female pupae suggests a potential association between hexamerin composition and sex-specific developmental requirements. Similarly, three major hexamerin complexes have been described in *An. gambiae*, including *AgHex*-1.1, *AgHex*-1.2, and *AgHex*-2, demonstrating greater complexity in hexamerin subunit composition in this species (6). These findings indicate that although hexamerins share a conserved role in nutrient storage, their molecular composition, developmental expression, and physiological contributions may differ among mosquito species. In *An. stephensi*, our previous investigation identified and functionally characterized a hexamerin homolog (*AsHex*; XP_035914531.1) during aquatic developmental stages, demonstrating its involvement in normal metamorphic progression (5). The present study extends these observations to adult female physiology, showing that *AsHex* is predominantly expressed in the fat body, exhibits increased transcript abundance at 24 h post-blood meal, and contributes to normal egg production. Thus, the findings across these mosquito species support a conserved association of hexamerins with nutrient-dependent physiological processes, while suggesting that their functional contributions may extend beyond metamorphosis to include adult reproductive physiology. However, direct functional comparisons among individual hexamerin isoforms remain necessary to establish whether these differences reflect species-specific functional specialization.

### 3.3 *AsHex* supports *P. berghei* oocyst development

*AsHex* silencing was associated with a marked reduction in oocyst burden compared with controls (Fig. 3a, b), and the difference in the oocyst counts was highly significant; representative mercurochrome-stained midguts were consistent with the quantitative data (Fig. 3c and 3 d). These results support a role for mosquito *AsHex* in creating a physiological environment that permits efficient *P. berghei* oocyst development. Previous work has shown that mosquito lipid and amino-acid metabolism influence *Plasmodium* development (2,8,22,).

**Fig 3.**
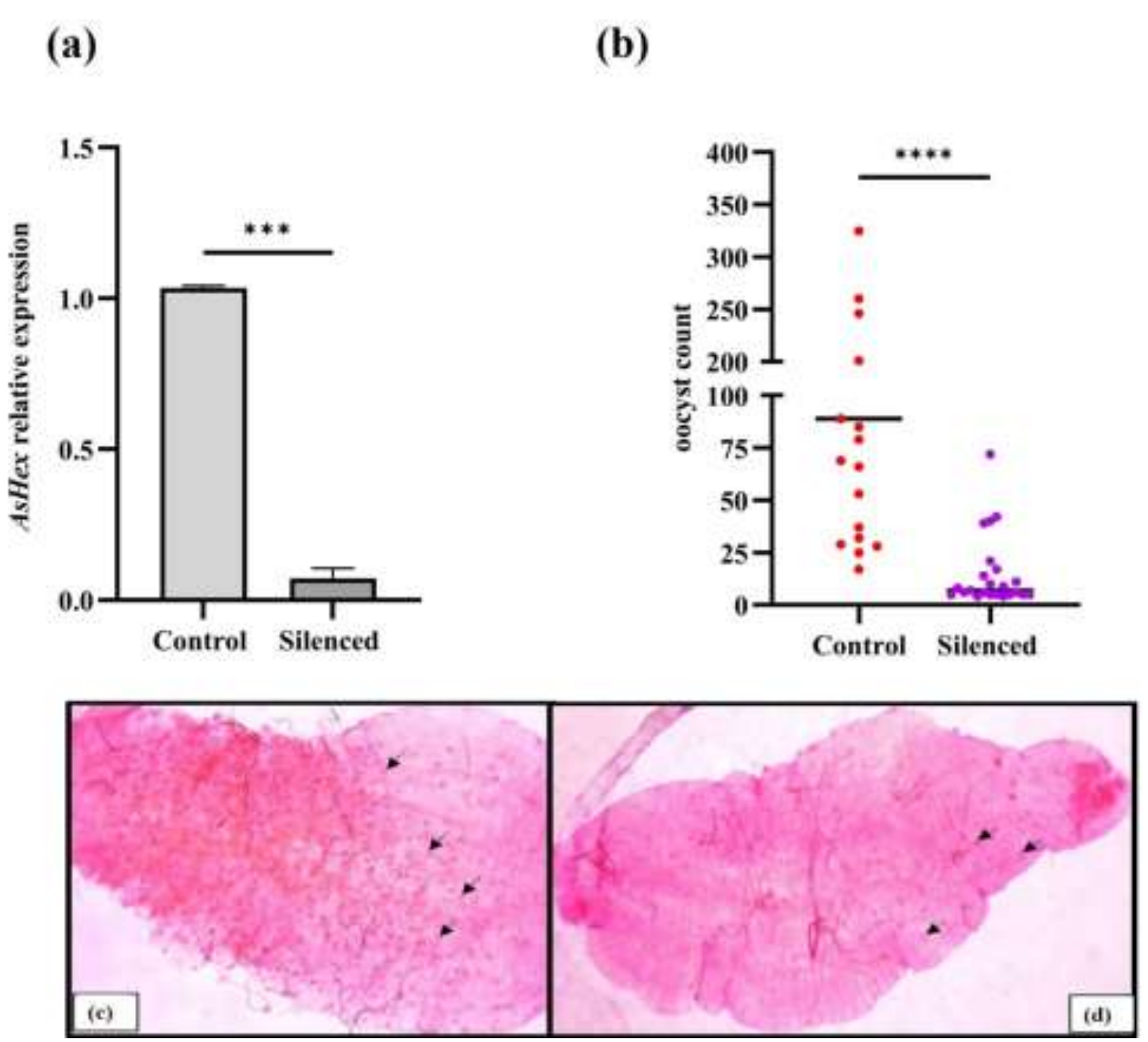
RNAi-mediated knockdown of *AsHex* hinder parasite development: **(a)** Relative expression analysis of *AsHex* in the adult female of 1-2 day old injected with *AsHex* dsRNA, found decreased expression of *AsHex* compared with *GFP* dsRNA-injected which was taken as controls (*p* < 0.0006) (n = 25, N = 3**). (b)** Dot-plot analysis revealed a significant reduction in the number of oocyst counts/per mosquito midgut in *dsAsHex*-injected females compared with *dsGFP* controls (*p* < 0.0001) (n = 11, N = 3). Each dot represents the number of oocyst/MG. Statistical significance was determined using the Shapiro–Wilk test, for normality followed by Mann Whitney test. Significance levels: **** *p* < 0.0001; *** *p* < 0.0006. **(c-d)** Comparative oocyst development following *AsHex* silencing. Representative mercurochrome-stained midgut from control and *dsAsHex* females under infected blood-feeding conditions. **(c)** *dsGFP-injected* female mosquito midgut shows abundant red-stained oocysts, indicating high *P. berghei* infection. **(d)** *dsAsHex* midgut displays a significant reduction in oocyst number in comparison to the control group injected with *dsGFP*. Oocyst in the midgut were captured using a digital imaging system integrated with a Magvision imaging software version (Magvision 4.11.20131) Magnus MLX Plus microscope at 4x.

### 3.4 *P. berghei* infection and *AsHex* depletion both reduce reproductive output

Because parasite development and mosquito reproduction both depend on host nutritional physiology (23), we next examined the reproductive effects of *P. berghei* infection on *An. stephensi*. Infected females laid significantly fewer eggs than uninfected blood-fed controls (Fig. 4a). No mature retained eggs were observed after oviposition, indicating that the lower egg numbers were not due to egg retention or defective oviposition. Rather, parasite infection reduced the number of eggs produced. This result is consistent with an infection-associated reproductive cost, but it does not by itself demonstrate direct competition between parasite and ovaries for the same nutrient. When compared infected control mosquitoes with infected *AsHex-silenced* mosquitoes, the egg output was further reduced (Fig.4b), indicating that *AsHex* contributes to reproductive output even in the context of parasite infection.

**Fig. 4:**
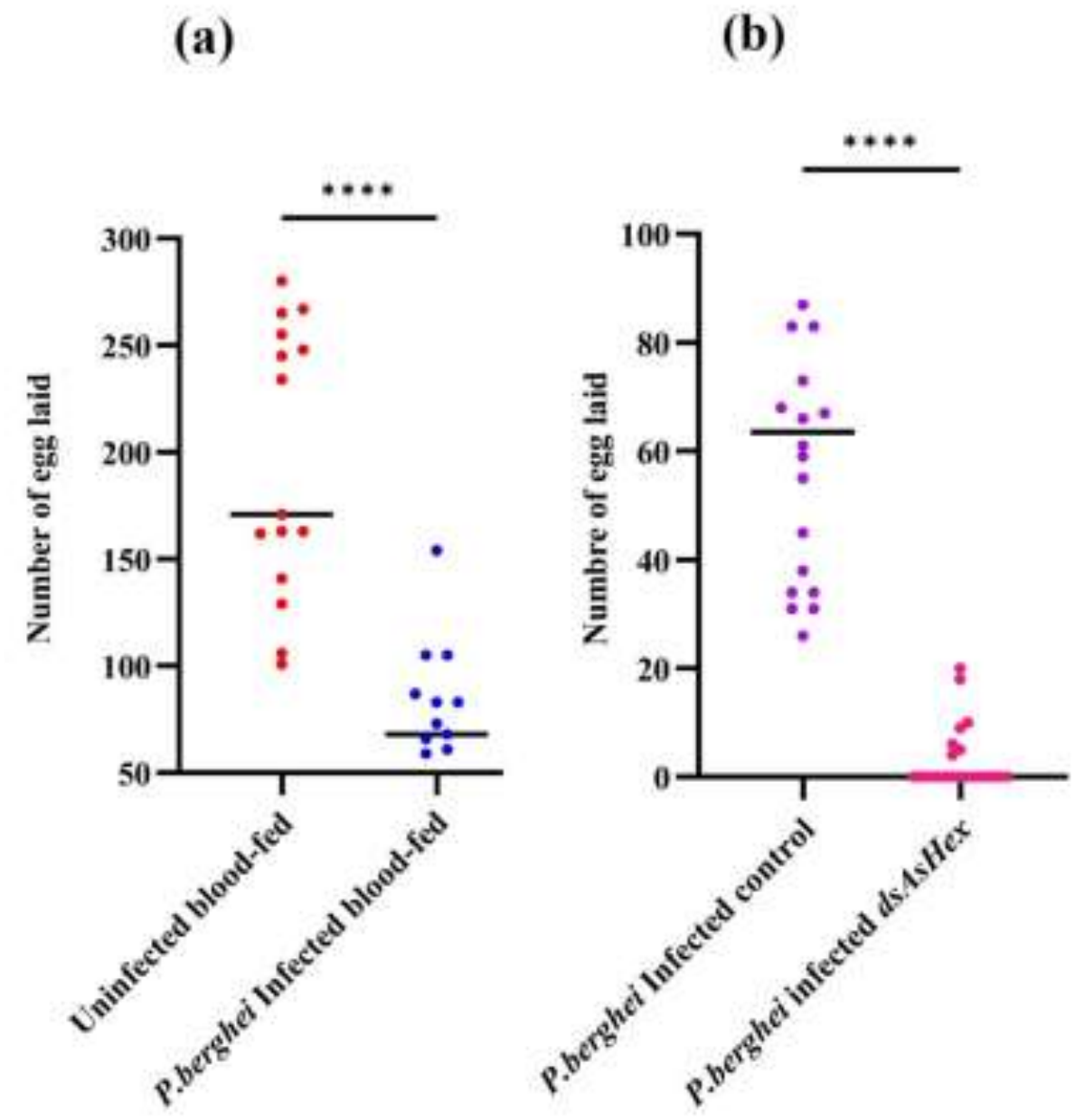
Reproductive outcome assessment in response to *Plasmodium* infection (a). Dot-plot analysis revealed a significant reduction in the number of egg laid in control group (uninfected blood-fed) females compared with infected blood-fed (*p* < 0.0001) (n = 8, N = 3). Each dot represents the number of egg laid per female. **(b)** Dot-plot analysis revealed a significant in the number of egg counts/per female in infected blood fed female mosquitoes compared with *dsAsHex*-injected infected blood fed females (*p* < 0.0001) (n = 8, N = 3). Statistical significance was determined using the Shapiro–Wilk test, for normality followed by Mann Whitney test. Significance levels: **** *p* < 0.0001; (N = number of biological replicates, n = number of mosquitoes for sample collection)

Together with the reduced oocyst burden observed following *AsHex* silencing (Fig. 3), these findings show that both mosquito reproduction and parasite development are sensitive to *AsHex* depletion. This shared dependence is compatible with a model in which *AsHex* contributes to a host nutrient pool relevant to both processes. However, the simultaneous reduction in fecundity and parasite burden after *AsHex* knockdown is not, on its own, evidence of a classical trade-off or direct resource competition; both phenotypes could also arise independently on a common host metabolic state. The reduction in fecundity associated with *Plasmodium* infection is consistent with prior work, although the magnitude and timing of reproductive costs vary across mosquito-parasite systems. In naturally infected *An. gambiae*, Hogg and Hurd reported a 17.5% reduction in egg production in mosquitoes with oocyst-stage *P. falciparum* infection, whereas sporozoite-positive mosquitoes did not show a detectable reduction in fecundity (24). Conversely, mechanistic work in *Anopheles* has previously shown that *Plasmodium* sporogony can exploit nutrient availability after reproductive investment, emphasizing that the relationship between reproduction and parasite development is temporally structured competition for resources (25).

Adult female *An. stephensi* obtain a blood meal to support egg maturation, and, blood feeding induces coordinated metabolic changes that direct nutrients toward vitellogenesis (4,26); the fat body activity increased transiently at 24 h post-blood feeding and was required for normal egg production. *AsHex* depletion also reduced the *P. berghei* oocyst burden. Together, these observations support a working model in which *AsHex* continues to support mosquito nutritional physiology used by both reproductive and parasite developmental processes (Fig. 5). This study identifies phenotypic associations between *AsHex* depletion, reduced mosquito fecundity, and lower *P. berghei* oocyst burden. These findings suggest a potential link between *AsHex*- associated physiology, mosquito reproduction, and parasite development; however, the underlying nutritional mechanism remains to be established. Simultaneously, whether these effects involve a shared nutrient pool or altered nutrient allocation remains to be investigated through direct measurements of nutrient availability and flux.

**Fig. 5:**
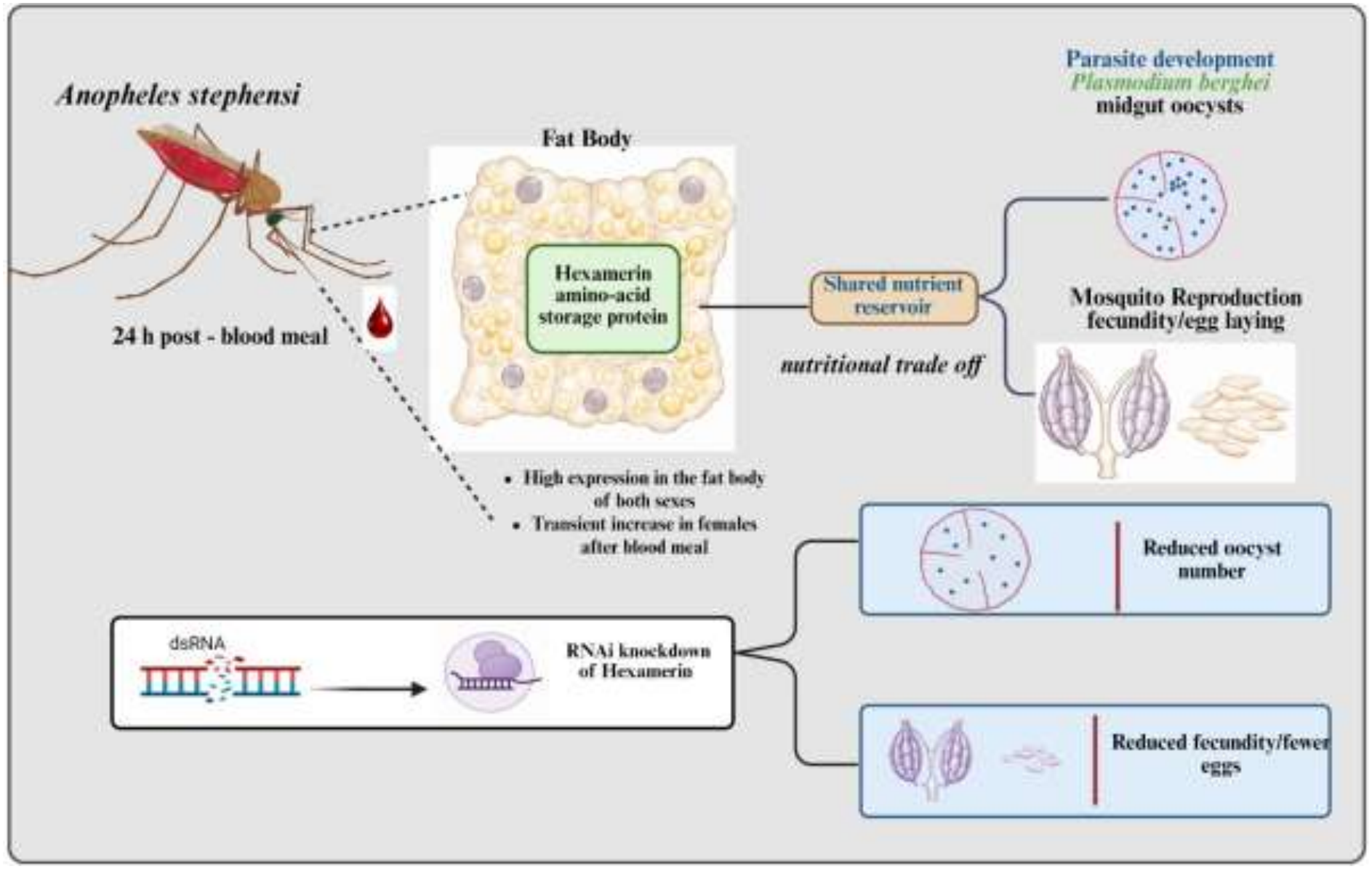
Proposed working hypothesis linking *AsHex* to mosquito reproduction and *Plasmodium* development. *AsHex* is highly expressed in the fat body and increases transiently after a blood meal. RNAi-mediated *AsHex* depletion reduces both egg output and *P. berghei* oocyst burden. The shared-nutrient-reservoir/nutritional-allocation relationship shown here is a hypothesis derived from the phenotypes.

## Limitations and future directions

Despite the insights provided by this study, several limitations exist which should be taken into account. The experiments were carried out using the *An. stephensi–P. berghei* biological system, which, although a widely used model for advancing the understanding of host -parasite interaction, does not represent a natural mosquito–parasite association. Therefore, the potential role of hexamerin in regulating mosquito fecundity and parasite development in natural vector– parasite systems, such as *An. stephensi–P. vivax* or *An. gambiae–P. falciparum* requires further experimentation. Nutrient partitioning during temporal overlap between mosquito egg production and parasite development within the vector was not directly measured. Parasite assessment was restricted to midgut oocyst burden, whereas oocyst maturation, salivary-gland sporozoite, and transmission were not quantified. In some mosquito–*Plasmodium* combinations, *Plasmodium* sporogony appears to utilize the host resources after reproductive investment (2). These variations in different mosquito -*Plasmodium* combinations, such as mosquito-*P. berghei*, which grows at low temperatures, show that, before generalizing the proposed role of hexamerin in mosquito–parasite nutritional interactions, future research employing functional approaches and natural mosquito–*Plasmodium* systems is important to explore; consequently, it will shed more light on the biological function of hexamerin and its potential as a target for disrupting both mosquito reproduction and malaria parasite transmission.

## Supporting information

Supplemental data sheet

## Acknowledgments

We would like to thank the ICMR-National Institute of Malaria Research insectary staff members for mosquito rearing. We thank Kunwarjeet Singh, Sattey Singh, Lipun, Nishant and Hemant for their technical assistance in the laboratory.

## Data and material availability

All data supporting the findings of this study are available within the article and its supplementary materials.

## Author contributions

Conceptualization: V.S., R.D.; Data curation: V.S.; Formal analysis: V.Sr., R.D.; Investigation: V.S., P.Y.,S.T.,S.K; Methodology: V.S., P.Y.,A.A.P.,R.D.; Project administration: R.D.; Resources: R.D.; Supervision: R.D., S.K., S.T.; Validation: V.S. R.D., S.K.: Visualization: V.S.; Writing – original draft: V.S.; Writing – review &editing: V.S., S.K., S.T., A.P.S, ; R.D.,J.K.,

## Institutional Review Board Statement

- All protocols for the cyclic colony of mosquito rearing and maintenance of the mosquito culture were approved by the ethical committee of the ICMR-National Institute of Malaria Research, New Delhi (protocol code NIMR/IAEC/2017-1/07 and date of approval 17 January 2017).
- All protocols for the parasite cycle and animal model se were approved by the CPCSEA-regulated Institutional Animal Ethics Committee (IAEC) of the National Institute of Immunology (NII), New Delhi, India (approval no. NII/IAEC/534/19), in accordance with the Prevention of Cruelty to Animals Act, 1960 (Wildlife Division, Ministry of Environment & Forest, Government of India) and the ARRIVE guidelines

## Informed Consent Statement

Not applicable.

## Statement on the Use of Artificial Intelligence (AI)

Artificial intelligence tools were used solely to assist in language refinement, organization of ideas, and improvement of clarity and coherence of the manuscript. However, all scientific concepts, interpretations, experimental design, data analysis, and final content verification were performed by the authors.

