## Supplemental data sheet for "Hexamerin mRNA suppression impairs fecundity and reduces *Plasmodium* oocyst burden in *Anopheles stephensi*": Final spplementary sheet_2026.pdf

*Correspondence: singhap@nii.ac.in; rkdixit@icmr.gov.in

**HEXAMERINE:** ASTE003772

1851 bp

```
ATGAAGCTCATCATCCTGGCGGTGGCGATCTCCCTGGCAGTTCTTGCCAGCGGATCCTACGTTCCAAG
CACCAAGTACGAAGCCAAGTATGCGGACAAGGACTTCCTGTTCAAGCAAAAGTTCTTCTTCGAAGTGC
TCCGAAACATTCACCTGCCGCTCAAGTATGAGGAATACATGCCGTACACCAAGACCTGGGTTGCCGAT
GAGTCCAAGTACAACGACTTCACTCAGGTGGCCGAGTTCTTCGACTGGTACAAGACTGGCGCCTTCCT
AGAGAAGGGCGAGATCTTCACCATCTACAATGAGCTCTACCTGCGCCAGACCTACGCTCTGTTCAGCT
TCCTGTACAACAGCGCCGACTGGGATACCTACTACAAGAATCTCATCTGGGCTCGTGACAACATCAAC
GAGGGCATGTTCATCTACGTCGTCCATCTGACCGTGATGCACCGCTCCGACCTGCAGGGTCTCGTCCT
GCCGGCCATCTACGAGATCTACCCGTACTACTTCTTCAACACTGACGTGATCCGCTCGATCAGCTACA
AGAAGCTGTACGATCCCAAGTTCGGATTCTACGGCAATGGCAAGTACAACGTCGTCTACGCTAACTAC
ACCGCCTCCTACCCGGTGGACTACTACAACAACTTCTACACCGAGGAGTACCTCAACTACTACACGGA
GGATATTGGTCTCAACTCGTACTACTACTACTTCATGATGGACTATCCGTTCTTCCTGGGCGGGGACA
AGTTCGGACTGATGAAGGATCGTCGCGGAGAGCTGTACTGGTACATGCACCAGCAGCTGCTGGCTCGC
TACAACCTGGAGCGTATGTCGAACTACATGGGCACGGTGAAGCCGCTGGTGTGGCGTTTCCCGCTCAA
GACCGGATACTTCTCGCTGTTGAGCTACTTCAACGGAGTGCCGTTCAAGAGCCGCGACTACAACTACA
TGCTCACCGACGAGTTCTACTACAAGCTGGACTGGATCAACAGCTGGGAGATGAAGATCCGCAAGATC
ATCGAGGATGGCTTCTACATCATGGAGGACGGCTCCCGCATCGACCTGCGTCTGCCGGAATCGATCGA
CTTCTTCGGAAACCTGCTCAACTCCAATGTGGATGGTGTCGACGCCAGCTACATGGGCTACATCGAGG
TGTTCTCGCGCCTGCTGCTGTCCGGAAACGACTACAACGCCTACAAGGTGTGGCCGTCCGCACTGATG
CAGTTCGAGACCAGCCTGCGTGATCCGGTCTTCTACCAGCTGTACGAGCGCTTCATCGATCTGTACTA
CTACTTCAAGCGATTCCTGCCCAGCTACACCTACGACGAGCTCAACTTCAACGGAGTCATCATCAAGG
ATGTCACCTTCGACAAGCTGGTGACCTACTTCGACTACTTCGATTCGGATGTCTCCAACGTGCTGCCG
ATGCCGTCGACCGACAAGTACTTCGACTTCGCCGTCTTCGCTCGCCAGCGTCGCCTCAACCACAAGCC
ATTCAGCTACACCATGAACGTCATGTCGGAGTACACCGGCAAGGCCATCATCCGCATGTTCCTCGGAC
CGAAGTTCGATCGCTTCTTCGACCTGCAGTACTACAAGAAGTACTTCTTCGAGCTCGACCAGTACATG
GTCGACTTCACCTCGGGCAAGAACACCTTCGTGCGCAACTCGCGCGACTTCTACTGGAGCGTCAAGGA
CCGTACCATGTACACCGACCTCTACAAGAAGATCATGCTCGGCTACAACGGACAGGAGAAGTTCACCC
TGGACATGTCGGAGGCTCACTGCGGATTCCCGGATCGTCTGATCTTGCCGAAGGGCTGGACCAGCGTA
AACTTTCTACTGTAA
```

→ Hex DSR Primer region

→ Hex DSR FW Primer

→ Hex DSR REV Primer

→ RT Hex Primer Region

→ Hex FW Primer

→ Hex REV Primer

| S.No. | Name | Sequence | Tm | Amplicon size |
| --- | --- | --- | --- | --- |
| 1 | Hex-FW | GCCATTCAGCTACACCATGA | 57.96 | 223 |
| 2 | Hex-REV | GGTGTACATGGTACGGTCCT | 58.81 | 223 |
| 3 | Hex-DSR FW | CTCCGAAACATTCACCTGCC | 59.20 | 283 |
| 4 | Hex-DSR REV | ACATGCCCTCGTTGATGTTG | 58.83 | 283 |

**T7 overhang Sequence - TAATACGACTCACTATAGGG**

**Fig.1 Complete hexamerin gene sequences and primer design for RT-PCR and dsRNA synthesis.**

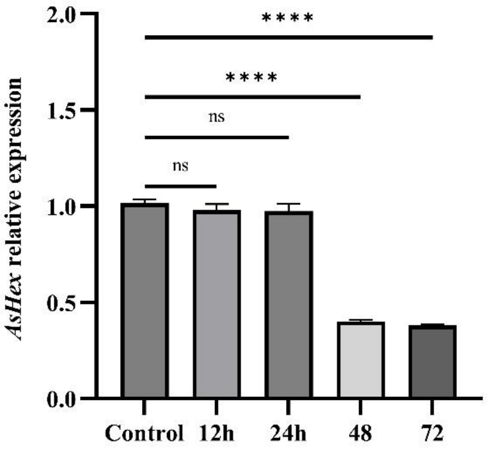


**Fig 2: Temporal expression profile of *AsHex* following dsRNA treatment.** Relative expression of *AsHex* was measured at 12 h, 24 h, 48 h and 72 h and compared with the control. Expression did not differ significantly from the control at 12 h ($p < 0.4212$) and 24 h ($p < 0.3519$). In contrast, expression was significantly reduced at 48 h ($p < 0.0001$) and 72 h ($p < 0.0001$) (n = 10, N = 3). All qPCR data were analysed using one-way ANOVA with Dunnett’s multiple comparison test. Statistical significance was determined using one-way ANOVA followed by Dunnett’s multiple comparisons test. Significance levels: **** $p < 0.0001$(N = number of biological replicates, n = number of mosquitoes for sample collection).

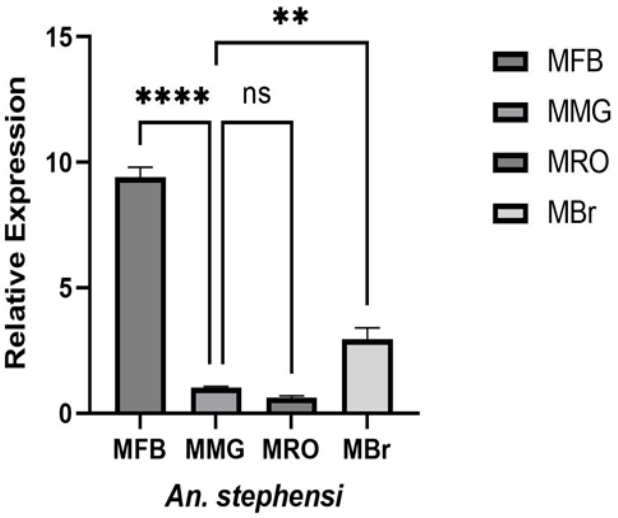

**Fig 3: Relative expression of Hexamerin gene in tissues of *Anopheles stephensi***. Bar graph representing the relative expression level of the gene in fat body (MFB), midgut (MMG), reproductive organs (MRO), and brain (MBr) of An. stephensi. The gene showed significant expression in the fat body than in the midgut (****, $p < 0.0001$) and brain (**, $p < 0.01$), whereas there was no significant difference in the midgut and reproductive organs (ns). Here: MFB: Male Fat body, MMG: Male Mid gut, MRO: Male Reproductive organ.

**Table S1:** List of primer and their sequences.

| S. No. | Name of the gene | Left primer | Right primer |
| --- | --- | --- | --- |
| 1. | Hexamerin (*AsHex*) | GCCATTCAGCTACACCATGA | GGTGTACATGGTACGGTCCT |
| 2. | Hex_DSR (*AsHex* dsr) | TAATACGACTCACTATAGGGC<br>TCCGAAACATTCACCTGCC | TAATACGACTCACTATAGGG<br>ACATGCCCTCGTTGATGTTG |
| 3. | As_RPS7 | ATG GTG TTC GGT TCC AAG GTG | CTTCTTGTTGTTGAACTCGAC<br>CTC |
| 4. | As_ACT | TGCGTGACATCAAGGAGAAG | GATTCCATACCCAGGAACGA |
